# Convergent restructuring of the VSD-C-linker interface underlies gating polarity across CNBD channels

**DOI:** 10.64898/2026.12.10.772683

**Authors:** Yongchang Chang, Jonathan Mount, Jenna L. Lin, Vinay Idikuda, Peng Yuan, Baron Chanda

**Author notes:** Department of Cell Biology, Harvard Medical School, Boston, MA 02115.

## Abstract

Hyperpolarization-activated HCN channels and depolarization-activated EAG/ERG channels share the same overall architecture within the CNBD ion channel family, yet the structural features that determine their opposite gating polarity remain poorly understood. Here, we determined cryo-EM structures of wild-type sea urchin HCN (spHCN) and a polarity-flipped mutant that activates upon depolarization. In the mutant, the S4 helix adopts an activated-like downward conformation while the pore remains closed, indicating that S4 movement alone is insufficient to open the channel. Extension of the intracellular end of S5 by approximately one helical turn keeps the pore shut despite downward S4 movement. Beyond these local changes, the polarity-flipped mutant exhibits a rearranged quaternary interface between the voltage-sensing domain (VSD) and C-linker of the neighboring subunit. Remarkably, the same interdomain rearrangements occur at least twice during evolution, resulting in hyperpolarization-dependent gating in both animal and plant lineages. Together, these findings show that reversal of gating polarity arises from a rewiring of electromechanical coupling through coordinated remodeling of the S4–S5 interface and the VSD–C-linker interaction.

**Teaser:** Gating polarity in CNBD family of ion channels is determined by rearrangements at the quaternary interface.

## Introduction

Hyperpolarization-activated cyclic nucleotide-gated (HCN) channels are crucial for generating rhythmic pacemaker activity across various excitable cells. For instance, in cardiac sinoatrial nodal cells, HCN channel modulation regulates heart rate(*1*). Furthermore, these channels play a critical role in governing neuronal oscillations in the brain(*2*, *3*). Dysfunction of HCN channels is linked to several pathological conditions(*4*), such as cardiac arrhythmia(*5*, *6*), heart failure(*7*), inflammatory and neuropathic pain, and epilepsy(*8*–*10*). HCN channels belong to the cyclic nucleotide-binding domain (CNBD) family of the voltage-gated ion channel superfamily(*11*). This family also includes depolarization-activated ether-à-go-go (EAG) potassium channels(*12*) and voltage-independent cyclic nucleotide-gated (CNG) channels(*13*–*15*).

Despite their remarkable functional diversity, all CNBD-containing channels share a common tetrameric structure consisting of four identical or homologous subunits. Each subunit contains four common structural elements, which include a voltage-sensing domain (VSD) and a pore domain in the transmembrane region, an intracellular C-linker and a C-terminal CNBD(*11*). In addition, each subfamily has its own unique features, such as HCN domain in the N-terminal region of HCN channels immediately before VSD(*16*), and PAS domain in the N-terminal region of EAG channels(*17*). While these unique structural features may modulate voltage-dependent gating, they are neither necessary nor sufficient to determine their opposite voltage dependencies(*18*–*20*). One plausible hypothesis is that, despite the overall conserved structure, subfamily-specific molecular interactions underlie their differing gating polarities. However, the relatively low sequence identity (<30%) between EAG and HCN channels complicates *a priori* identification of these interactions.

To better understand the mechanisms underlying voltage-dependent gating in CNBD-containing channels, the sea urchin (*Strongylocentrotus purpuratus*) HCN (spHCN) channel has emerged as an exceptionally valuable model system(*21*). Functional studies of spHCN channels over the years have shown that their voltage-dependent gating is remarkably malleable to mutations and other manipulations. Notably, introducing a disulfide cross-link between the voltage sensor (S4) and S5 with the C-linker reverses gating polarity from hyperpolarization- to depolarization-activated(*22*). In 2020, Ramentol et al. identified two specific mutations, one in S4 and another in the S5 segment, that together are sufficient to completely invert the gating polarity of spHCN channels(*23*). These authors and others(*24*) have also reported additional mutations in spHCN channels that produce bipolar gating behaviors, in which channels open at both hyperpolarizing and depolarizing voltages but remain predominantly closed at intermediate membrane potentials.

This dramatic ability of spHCN channels to alter their voltage-gating polarity with two mutations makes them ideal for exploring the minimal structural determinants underlying gating polarity. Recently, Lin et al. also found that single-point mutations in the CNBD could invert gating polarity(*20*); however, these mutations were made in the background of an HCN-EAG chimera, not wild-type channels. In the current study, we determined the high-resolution structures of the wild-type spHCN channel and a double-mutant variant that activates only upon depolarization. Our structural analysis revealed that, in the mutant channel with switched gating polarity, the intracellular portion of S5 remains structured even when S4 adopts a downward activated-like conformation while the pore remains closed. In addition, the polarity-flipped mutant exhibits a rearranged quaternary interface between the VSD and C-linker, suggesting that inversion of gating polarity not only locally remodels the S4-S5 interface, but also adjusts the relative positioning of these domains. Functional experiments demonstrated that disrupting helicity at the intracellular end of the S5 segment leads to constitutively open channels, underscoring the importance of structural transitions in this region for pore opening upon hyperpolarization.

## Results

### spHCN architecture is similar to vertebrate HCNs but with a shorter S4

To obtain sufficient spHCN protein for cryo-EM analysis, we deleted 81 residues from the disordered region in the C-terminal end (679–759) after the CNBD. Patch-clamp recordings in HEK293 cells showed that this deletion construct exhibits voltage dependence comparable to full-length spHCN for both wild-type (Figure S1A) and spHCN-W355N-N370W mutant (Figure S1B). This construct with C-terminally fused EGFP expressed robustly in *Pichia pastoris* but displayed a broad peak in size-exclusion chromatography (Figure S1C). Replacing EGFP with the thermostable thermal green protein (TGP)(*25*) substantially improved sample homogeneity (Figure S1D) and stabilized the spHCN in its tetrameric form (Figure S1E). Removing TGP resulted in dimer-dominated 2D classes in cryo-EM single-particle analysis, with a well-defined 3D dimer (Figure S1F), whereas with TGP, we obtained a cryo-EM map at an overall resolution of 3.5 Å, but the VSD remained poorly resolved (>5 Å; Figure S1E).

To further optimize this construct for structural studies, we introduced apocytochrome b562 (BRIL) at several positions, including the S1–S2 loop, before and after the HCN domain. After additional rounds of optimization, the final construct, henceforth called spHCN-WT, had BRIL directly inserted before the HCN domain, and the N-terminal domain before the HCN domain was deleted (Figure S1G). The structure of spHCN-WT with an intact BRIL and TGP fusion with an SEC profile in Figure S1H was solved in 0.02% GDN at a global resolution of 3.07 Å with C4 symmetry imposed (Figure 1A, B, Figure S3) with segmented display in Figure S4. Comparison with human HCN1 reveals several notable differences despite a highly conserved overall architecture. Sequence alignment shows that the S4 helix in spHCN is four residues shorter than in mammalian HCN channels (Figure 1C), corresponding to a one-turn shortening and an approximately 5 Å truncation at the C-terminal end (Figure 1D). In contrast, the start of the S5 helix is of identical length in sea urchin and mammalian HCNs. Additional deviations are observed in the cytosolic C-linker B′ helix, particularly near its C-terminal end, and in the HCN domain (Figure 1D,E).

**Figure 1.**
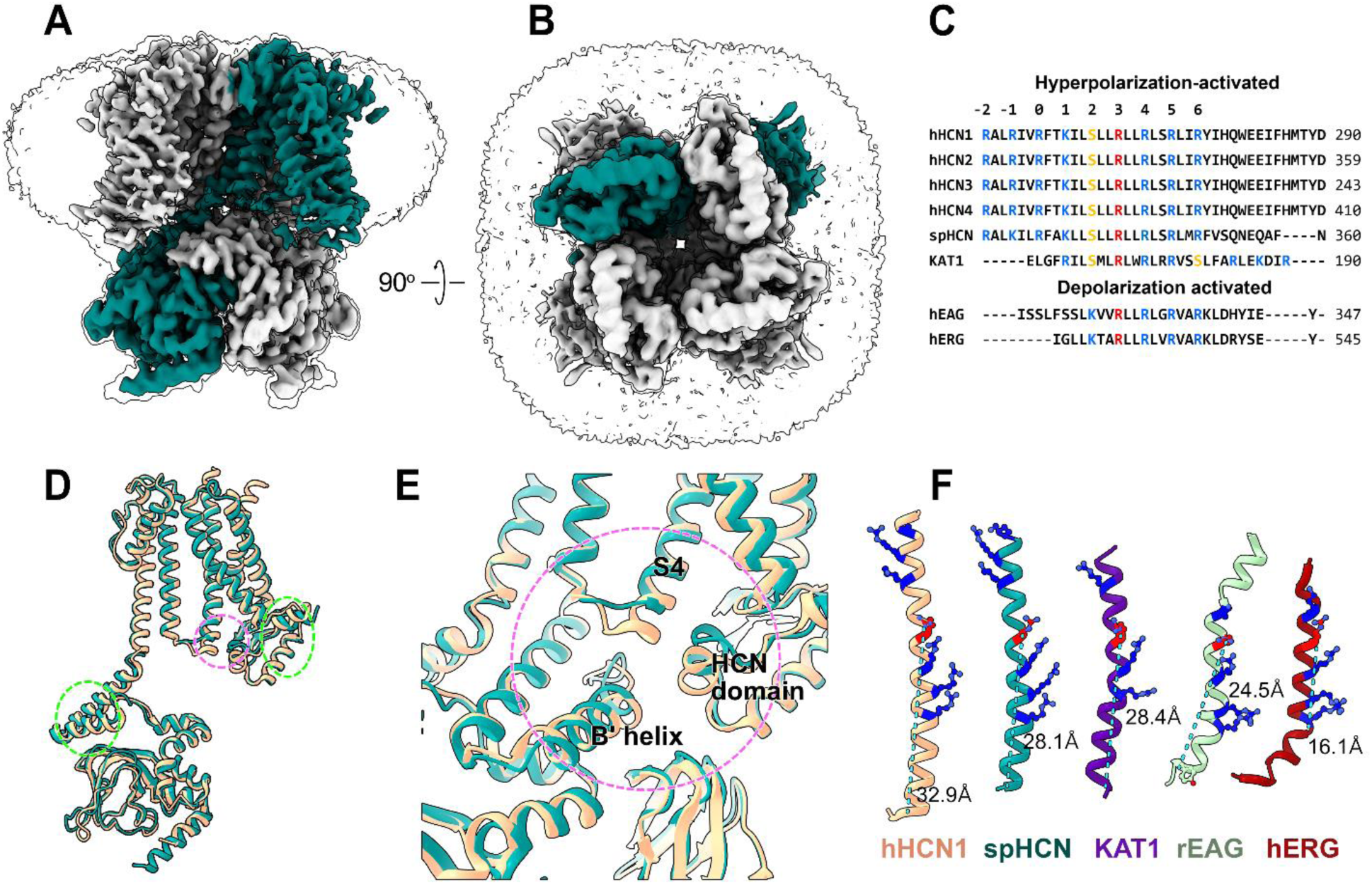
spHCN resembles mammalian HCN channels but contains a shorter S4 helix. (A) Side view of the spHCN-WT cryo-EM map, with one subunit colored teal. (B) Bottom view of the spHCN-WT cryo-EM map. (C) Sequence alignment of the S4 voltage-sensing helix from hyperpolarization-activated channels (human HCN1–4, spHCN, and the plant channel KAT1) and depolarization-activated channels (human EAG and ERG). (D) Alignment of a single spHCN subunit model (teal) with hHCN1 (light salmon). The C-terminal end of S4 in spHCN is shorter by approximately one helical turn than in hHCN1 (pink oval), corresponding to a four-residue truncation, as shown in (C). Green circles mark additional local deviations in the C-linker and HCN domain. (E) Superposition of two-subunit models of spHCN and hHCN1, showing the shorter S4 in spHCN, together with an upward shift of the neighboring C-linker B′ helix and the HCN domain within the same subunit, which preserves similar interdomain interactions. (F) Comparison of S4 segments from closed-state HCN1 (PDB: 5U6O), spHCN-WT, KAT1 (PDB: 6V1X), EAG-up (PDB: 8EOW), and ERG (PDB: 8IO4). The first helical turn of S4 in spHCN-WT is not shown because it is unresolved. All S4 helices are aligned using the R3 gating charge residue, highlighted in red as in (C). Distances were measured between the β-carbons of R3 and the residue at the C-terminal end of the S4 helix.

The shorter S4 helix in spHCN is accompanied by coordinated repositioning of interacting elements in the C-linker and HCN domains. Specifically, the C-terminal end of the B′ helix from the neighboring subunit shifts upward and inward to maintain interactions with residues near the C-terminal end of S4 (Figure 1D,E). Similar adjustments are observed in helices of the HCN domain that interact with S4. Consistent with this, the largest deviation in the C-linker between spHCN and hHCN1 occurs at the end of the B′ helix—residue R510 in spHCN is displaced by ∼3.7 Å upward and inward relative to the corresponding Q440 in hHCN1 (Figure 1D,E). Together, these rearrangements likely reflect adaptation for the shortened S4 helix while preserving comparable inter- and intra-subunit interactions.

We next compared the structure of the S4 segment of spHCN with those of other representative voltage-gated ion channels. Sequence alignment shows that mammalian HCN1–4 possess the longest S4 helices, whereas the S4 helix in spHCN is truncated by four residues at its C-terminal end (Figure 1C). To quantify differences in S4 length, we measured the distance between the Cβ atom of the R3 position and that of the terminal residue of the S4 helix (Figure 1F). This distance is 32.9 Å in HCN1 and ∼28 Å in both spHCN and KAT1. In contrast, the corresponding distance is 24.5 Å in rEAG1 and only 16 Å in hERG. Thus, although the S4 helix in spHCN is shorter than in mammalian HCN channels, it remains at least ∼4 Å longer than the S4 helices of depolarization-activated channels, supporting a conserved structural distinction between hyperpolarization- and depolarization-activated members of this family. We also note that the shortened S4 helix in hERG appears to result from a bend at the R6 position and may reflect a unique open-state pore conformation of that structure.

### Cryo-EM Structure of a Polarity-Reversed spHCN Channel

The two mutations, W355N and N370W, which reverse the gating polarity of spHCN, were introduced on the spHCN-WT construct background. We first tested whether this polarity switch is preserved in the presence of the Δ81C C-terminal deletion. As shown in Figure S1B, the double mutant with the C-terminal deletion indeed displays reversed voltage dependence, with a V_1/2_ of ∼+27 mV, similar to that reported for the full-length W355N–N370W spHCN mutant. We next determined the cryo-EM structure of this double mutant (named as spHCN-NW bearing an N-terminal flag-tag and a BRIL and a C-terminal TGP tag as shown in Figure S1G, I) in the presence of DM to a global resolution of 2.97Å (Figure S5). However, local resolution of S4 at bottom half is ∼5Å. With symmetry expansion and localized 3D classification and local refinement, we obtained a structure with 3.18Å overall resolution and ≤4Å resolution for S4. We resolved all the side chains of S4 from the beginning to the point beyond the charge transfer center from the density map. This allowed us to determine the S4 registry relative to the charge transfer center with high confidence. After B-factor sharpening of these two maps, we obtained a composite map for model building.

As shown in Figure 2, the overall architecture of spHCN-NW closely resembles that of spHCN-WT (Figure 2A-C), but several key differences are evident. Local alignment of the VSD (Figure 2D) reveals that while the overall fold is preserved, the S4 segment in the double mutant is two helical turn shorter than in the wild-type channel in the bottom. The S4 of spHCN-WT ends at N360, whereas the S4 of spHCN-NW ends at S353. Comparison of the pore domain (Figure 2E) shows that secondary structure is maintained with some extension in the bottom of S5, but the S5 helix in the mutant is tilted relative to wild type. In contrast to the changes observed in the VSD and pore domain, the CNBD structure is indistinguishable between the mutant and spHCN-WT (Figure 2F).

**Figure 2.**
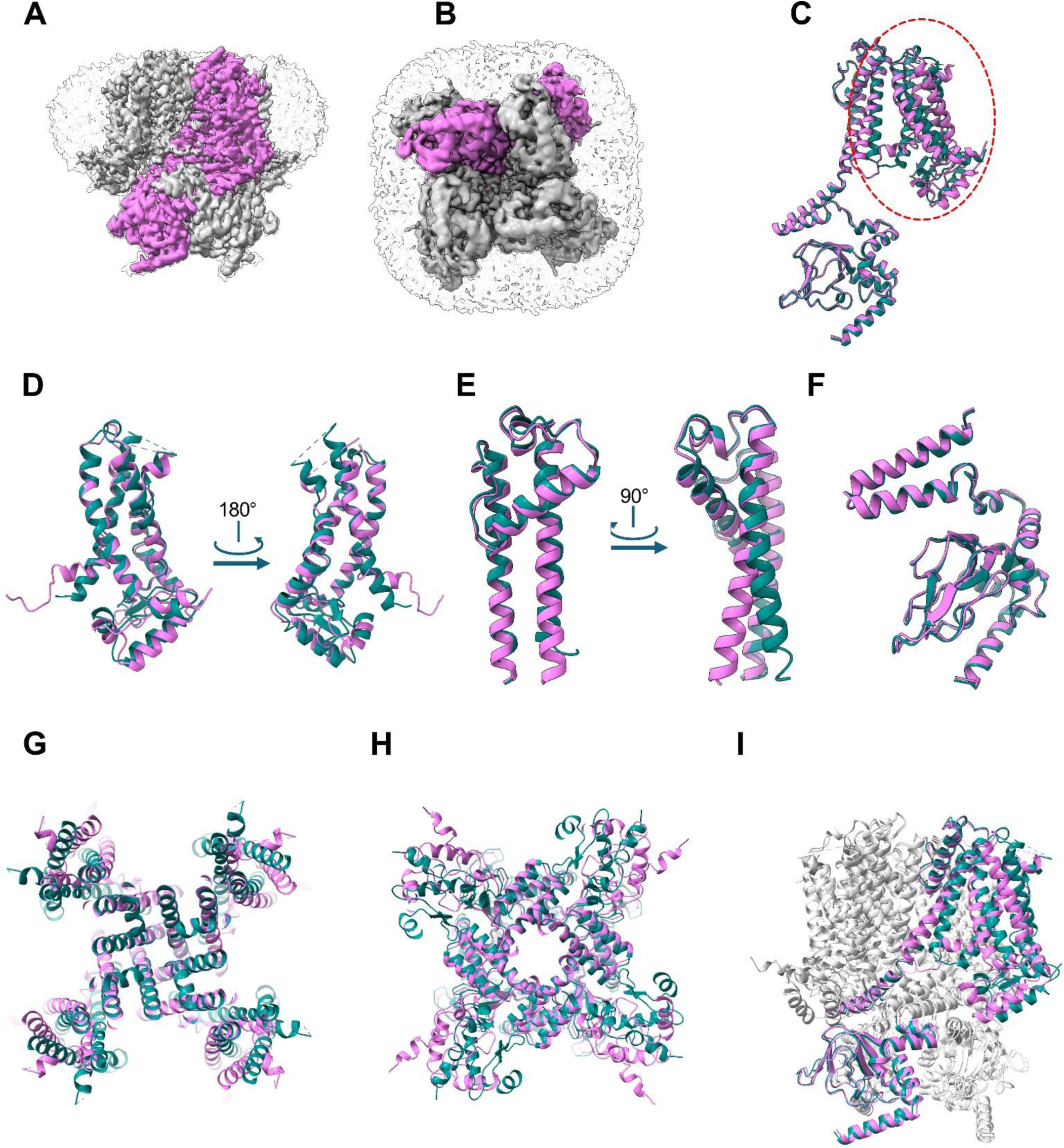
The polarity-switched mutant exhibits structural changes at domain interfaces. (A) Side view of the spHCN-NW cryo-EM map, with one subunit model colored orchid. (B) Bottom view of the spHCN-NW cryo-EM map. (C) Alignment of a single spHCN-NW subunit (orchid) with spHCN-WT (teal), showing that the largest deviation extends from the HCN domain through the VSD to the middle of S5 (red circle). (D) Front and back views of the HCN domain and VSD from spHCN-WT and spHCN-NW aligned to S1-S2 domains. (E) Two views of the locally aligned pore domains from spHCN-WT and spHCN-NW. (F) Local alignment of the C-linker and CNBD from spHCN-WT and spHCN-NW. (G) Top view of the spHCN-WT and spHCN-NW tetramers in the transmembrane region, aligned by their S6 helices. (H) Top view of the same aligned structures shown in (G), but sectioned at the level of the C-linker. (I) Side view of the full spHCN-WT and spHCN-NW channels, highlighting the position of the aligned subunit shown in (C).

To assess how the VSD and CNBD are positioned relative to the pore domain, the two structures were aligned by superposition of their S6 segments (Figure 2G). Relative to the wild-type structure, both the VSD and S5 are rotated clockwise when viewed from the extracellular side. Interestingly, the A′–B′ helices of the C-linker exhibit a slight counterclockwise rotation, whereas the helices associated with the HCN domain rotate clockwise (Figure 2H). This clockwise rotation of the HCN domain is consistent with the movement of the VSD. Thus, despite a conserved overall geometry, the spHCN-NW exhibits substantial differences at the secondary, tertiary, and quaternary levels (Figure 2I).

### Ion conduction pathway is occluded in both WT and mutant spHCN

To determine the conducting state of the wild-type and mutant channels, we used HOLE to map the water-accessible regions of the central pore in spHCN-WT and the spHCN-NW mutant (Figure 3A,B). The resulting maps indicate that the overall water-accessible pore architecture is highly similar in the two structures. Pore radius profiles show that the narrowest region of the spHCN-WT channel is ∼0.75 Å at I460, which is nearly identical to that observed in the closed pore of wild-type hHCN1 (PDB: 5U6O). In the spHCN-NW mutant, the pore radius of the narrowest region of the channel is ∼0.71 Å at Q468 (Figure 3C). Thus, the pore conformation of spHCN-NW most likely corresponds to a closed state. Comparison of spHCN-WT and spHCN-NW in the pore domain (Figure 3D,E) shows that except for the bottom of S5, the pore lining domain and P-helix are nearly identical.

**Figure 3.**
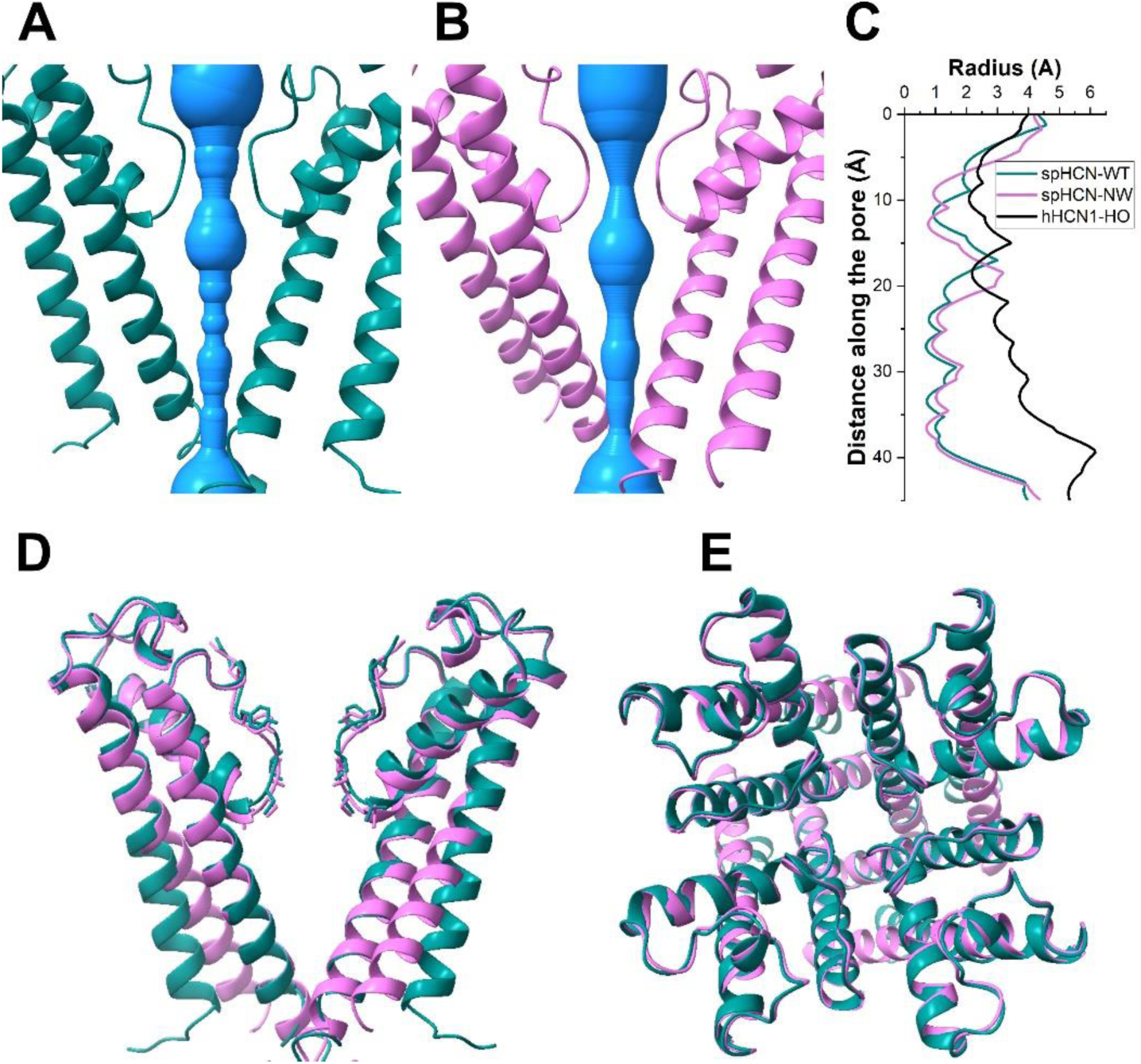
Ion conduction pathways are closed in both wild-type and polarity-switched spHCN. Ion conduction pathways shown in blue for spHCN-WT (A) and spHCN-NW (B) were generated using the HOLE program. (C) HOLE plot showing the pore radius as a function of position for wild-type and mutant spHCN. For comparison, the pore radius profile of the open-state HCN1 structure is also shown (PDB: 8T50; see Methods). (D) Side view and (E) top view of spHCN-WT (teal) and spHCN-NW (orchid) aligned using their S6 helices. Comparison of the two structures shows that the selectivity filter and S6 helices are nearly superposable, whereas the S5 helices are displaced relative to one another. These analyses show that the ion conduction pathway is closed in both wild-type and polarity-switched spHCN mutant.

Given that the conductance–voltage relationship indicates that ∼80% of channels are closed at 0 mV (Figure S1B), it is unsurprising that the pore remains closed in our structures, even though spHCN-NW is depolarization-activated. While we anticipated a subpopulation of particles with an open pore, no such class was observed in the high-resolution 3D reconstructions. One possibility is that the open state is structurally heterogeneous under our experimental conditions, thereby causing binning with broken particles in 3D classification.

### S4 and S5 interface is extensively remodeled in the polarity-switched mutant

To determine the position of S4 in the mutant relative to WT and other HCN channels, we aligned the structures of spHCN-WT and the spHCN-NW mutant by superimposing the charge-transfer center in the structurally conserved S1 and S2 segments. To enable direct comparison with mammalian HCN channels, we compared the structures of human HCN1 with the voltage-sensor in the resting (hHCN1-DC, PDB: 5U6O)(*16*) and activated states (hHCN1-HC, PDB: 6UQF)(*26*). Note that the pore is closed in both instances. The last panel shows the activated voltage-sensor of HCN1 in an open-pore conformation (hHCN1-HO, PDB: 8T50)(*27*) (Figure 4A).

**Figure 4.**
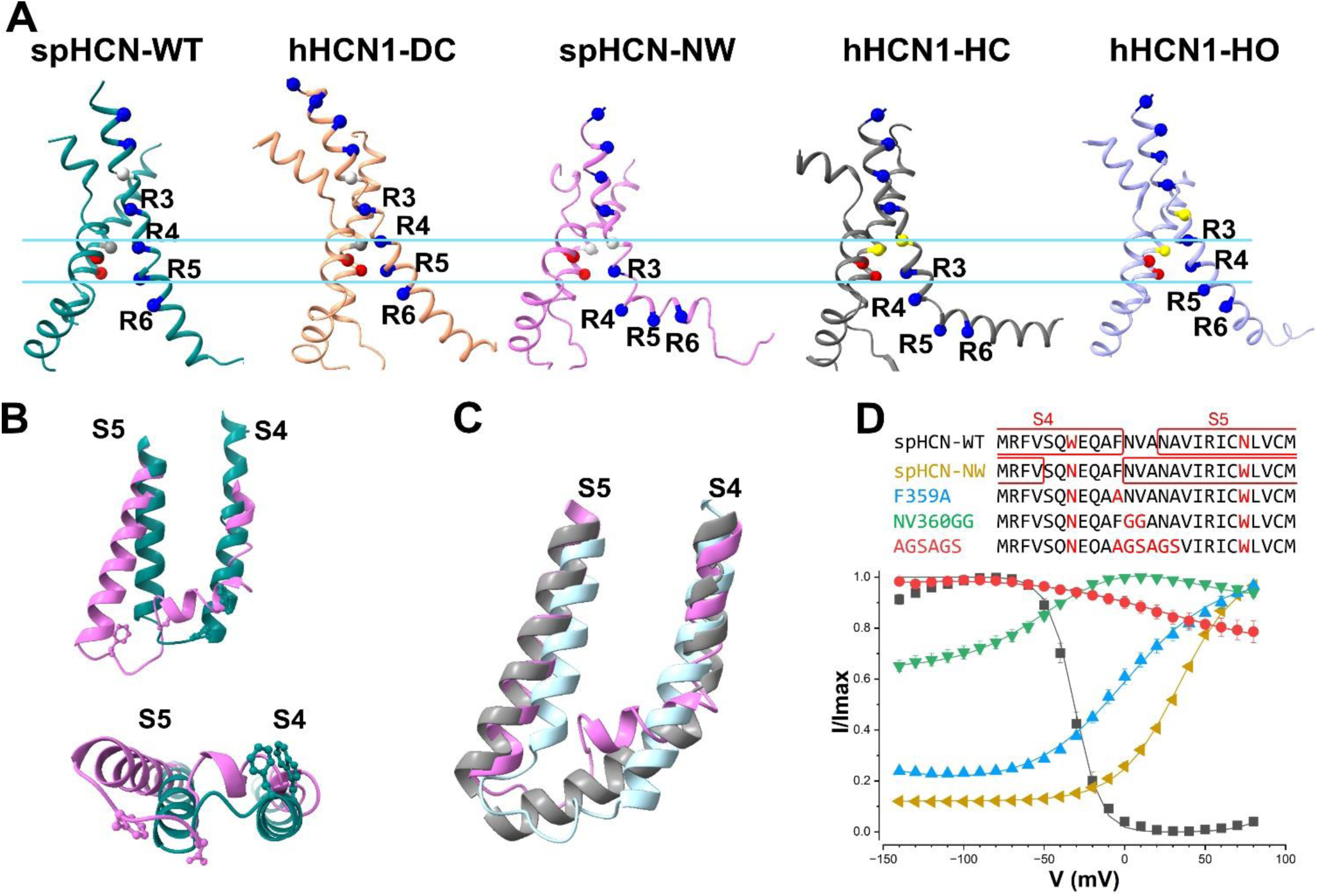
The spHCN-NW mutation alters the intracellular S4–S5 gating interface. (A) Comparison of S4 gating charges shown in blue relative to the gating charge transfer residues shown in gray and red in wild-type spHCN (spHCN-WT), closed-state human HCN1 (hHCN1-DC; PDB: 5U6O), spHCN-NW, human HCN1 in the hyperpolarized closed-pore state (hHCN1-HC; PDB: 6UQF), and human HCN1 in the hyperpolarized open-pore state (hHCN1-HO; PDB: 8T50). (B) Comparison of the intracellular S4–S5 gating interface in spHCN-WT (teal) and spHCN-NW (orchid), shown in side view (top) and bottom view (bottom). (C) Side-view comparison of the intracellular S4–S5 gating interface in spHCN-NW (orchid) with hHCN1-HC (gray) and hHCN1-HO (light blue). (D) Top: Sequence alignment of the S4–S5 interface in wild-type spHCN and the mutants tested in this study. Bottom: Normalized I–V plots for spHCN-WT and mutants (mean ± SEM). Continuous lines represent least-squares fits of the data to a double Boltzmann equation with activation in both voltage directions. Symbols are: ▪: WT, ◄:MUT, ▴: F359A, ▾:NV360GG, ●:AGSAGS, ◆:IR366GG.

In spHCN-WT, the R4 charge is positioned close to F260 in the S2 segment, which is part of the charge-transfer center, similar to the resting-state S4 conformation in other hyperpolarization-activated channels (Figure 4A). In contrast, in the spHCN-NW mutant, serine at 338 position, which is about two helical turns above R4, is positioned close to F260. This downward movement of S4 in the mutant is accompanied by a bend at serine 346. Notably, these structural changes closely resemble those seen in the hHCN1-HC structure, where the voltage sensor is locked in an activated conformation.

Comparison of the S4–S5 region near the intracellular gating interface reveals additional differences (Figure 4B). In the spHCN-NW mutant, the S4 helix is shortened by about two turns due to unwinding at its intracellular end. F359, which caps the C-terminal end of S4 in spHCN-WT, is repositioned to the N-terminal boundary of the extended S5 helix in spHCN-NW. Despite this apparent loss of secondary structure, well-defined cryo-EM density is observed for this region, indicating that it is not highly flexible and likely reflects stabilization through interactions with neighboring elements.

In contrast to S4, the S5 helix in the spHCN-NW mutant becomes longer as three residues that were part of the unstructured linker adopt a helical conformation (Figure 4B). The bottom of the S5 helix is also laterally displaced relative to S6 compared to spHCN-WT. Notably, a similar extension and repositioning of S5 is observed in the hHCN1-HC structure, in which the pore remains closed. By contrast, in the hHCN1-HO structure, S5 shortens due to unwinding at its N-terminal end, reducing its length by about one helical turn and opening the pore (Figure 4C). Together, these structural differences indicate that N-terminal unwinding of S5 is a prerequisite for pore opening. In the spHCN-NW mutant, further extension of the S5 helix appears to prevent this unwinding, thereby locking the pore closed despite the activated position of S4.

To directly test this idea, we introduced mutations designed to disrupt helicity within the extended S5 region. As shown in Figure 3D (top), the additional residues incorporated into the N-terminal end of S5 extend the helix through N360, which lies immediately adjacent to F359 — the terminal capping residue of S4 in spHCN-WT. Thus, three residues (N360–A362) that form a loop in spHCN-WT become helical in spHCN-NW. Mutation of F359 to alanine in the spHCN-NW background has little effect on channel gating. In contrast, replacement of the two terminal capping residues of the extended S5 helix markedly impairs channel closure, even at hyperpolarized potentials. Similarly, the introduction of AGS repeats spanning positions F359–A364 prevents channel closure at hyperpolarized potentials (Figure 4D, bottom). Together, these functional data support the conclusion that extension of the S5 helix in the spHCN-NW mutant is a key determinant of its inability to open at hyperpolarized potentials, despite downward movement of the voltage sensor.

### Polarity switch drives a conserved quaternary rearrangement at the VSD–C-linker interface

Next, we wondered whether the changes in secondary structure at the intracellular S4–S5 gating interface are accompanied by additional changes in quaternary structure. Aligning the pore-lining helices of spHCN-WT with those of depolarization-activated rEAG1-WT reveals that the VSD is displaced toward the C-linker of the neighboring subunit, while the A′–B′ helices of the C-linker are displaced in the opposite direction (Figure 5A, C), reducing the angular separation between them relative to spHCN-WT.

**Figure 5.**
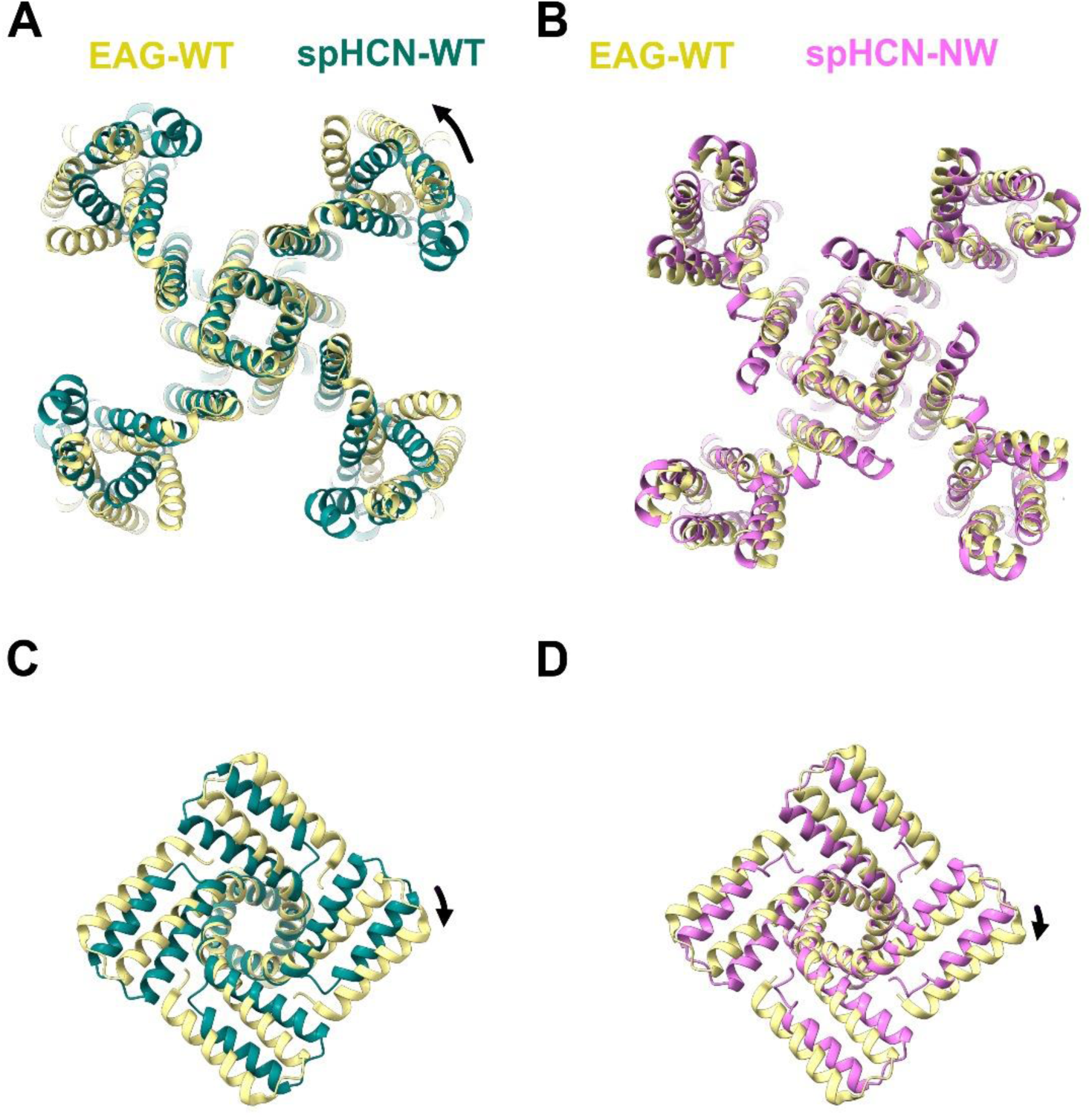
spHCN-NW shifts the VSD–C-linker arrangement toward an EAG-like configuration. (A) Comparison of spHCN-WT and EAG-WT in the transmembrane domain viewed from the extracellular side. (A), the VSD of EAG-WT is rotated clockwise relative to spHCN-WT, and this rotation extends into the lower half of S5. (B) In contrast, the A′–B′ region of the EAG C-linker, shown together with S6, is rotated counterclockwise relative to spHCN-WT. (C, D) Comparison of spHCN-NW and EAG-WT viewed from the extracellular side. (C) The VSD of spHCN-NW is positioned closer to that of EAG-WT than to that of spHCN-WT, reducing the apparent clockwise displacement between spHCN-NW and EAG-WT. (D) The A′–B′ region of the EAG C-linker remains counterclockwise-shifted relative to spHCN-NW, but the magnitude of this shift is smaller than in the comparison with spHCN-WT.

Interestingly, the same comparison with spHCN-NW shows that its VSD and pore are nearly superposable with those of rEAG1-WT (Figure 5B), indicating that the polarity-inverting mutations shift the VSD toward the depolarization-activated configuration. However, the C-linker helices of spHCN-NW remain closer to the spHCN-WT arrangement (Figure 5D). This partial quaternary transition in the mutant prompted us to ask whether a more complete rearrangement is seen across naturally occurring channels with opposite gating polarity.

To address this, we systematically compared closely related depolarization- and hyperpolarization-activated channels across the entire CNBD family (Figure 6A–D, intracellular view). In every case, the VSD and A′–B′ helices of the C-linker move in opposite directions: the VSD shifts toward the C-linker of the neighboring subunit while the C-linker moves away, reducing their angular separation in all depolarization-activated channels examined (see Supplementary movies 1, 2 and 3).

**Figure 6.**
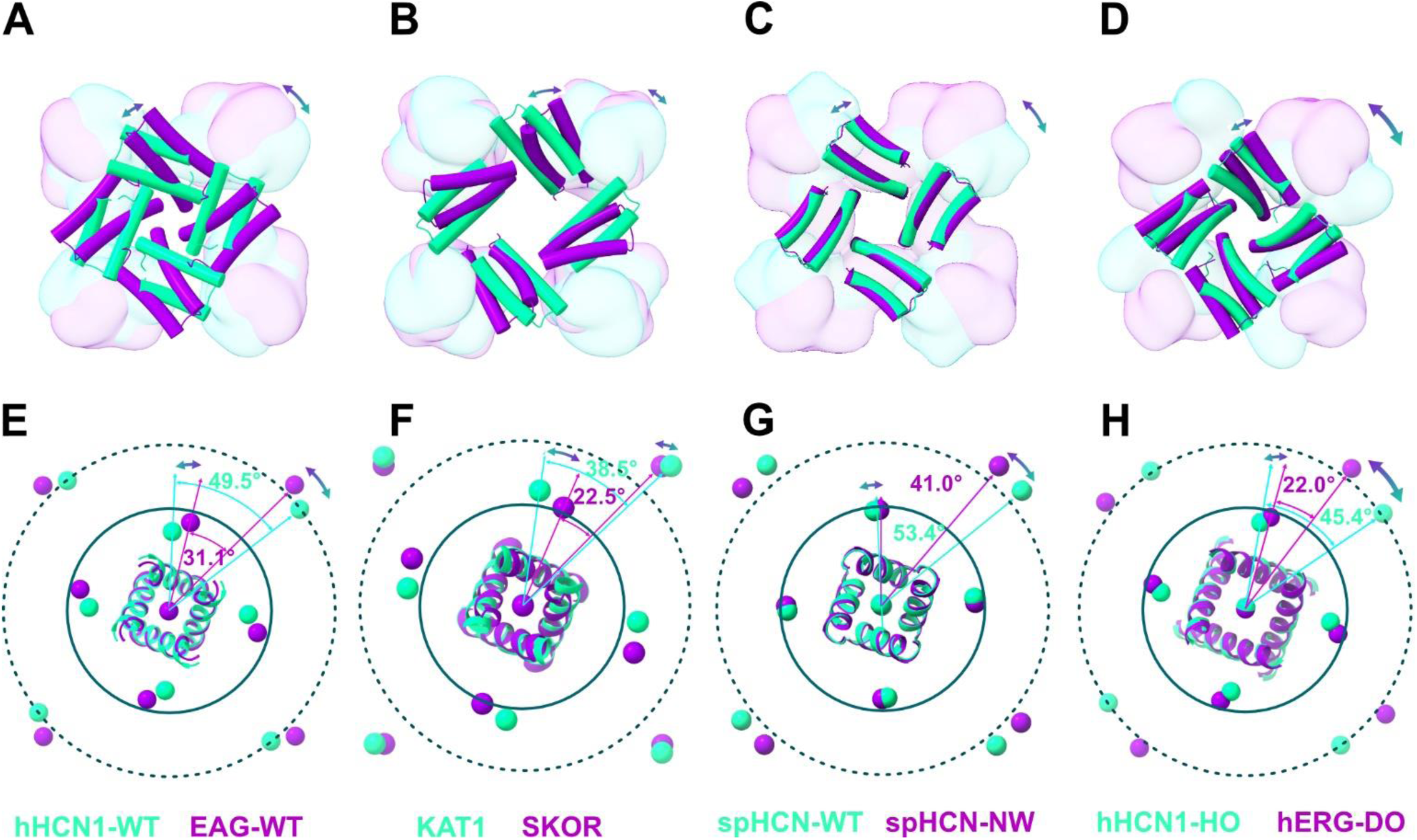
Depolarization-activated CNBD channels show reduced angular separation between the VSD and C-linker. (A–D) Intracellular views of the VSD shown as a volume map and the A′–B′ helices of the C-linker shown in tubular representation for related depolarization-activated (deep violet) and hyperpolarization-activated (medium spring green) channels. (E–H) Centroid plots showing the relative positions of the VSD on the outer circle and the A′–B′ helices of the C-linker on the inner circle. All structures were aligned using the pore-lining S6 helices. Angular displacement was measured around the central axis between the centroid of the VSD and the centroid of the interacting A′–B′ region of the C-linker from the neighboring subunit. Depolarization-activated channels are shown in teal, and hyperpolarization-activated channels are shown in magenta. (A, E) Comparison of human HCN1-WT (PDB: 5U6O) and EAG-WT (PDB: 8EOW). The VSD is closer to the cognate A′–B′ region of the C-linker in EAG than in HCN1. Accordingly, the rotational angle between the two centroids is smaller in EAG (31.1°) than in HCN1 (49.5°). (B, F) Comparison of plant hyperpolarization-activated KAT1 (PDB: 6V1X) and depolarization-activated SKOR (PDB: 8WTZ) channels. Similar to animal CNBD channels, the rotational angle between the VSD and C-linker centroids is smaller in SKOR (22.5°) than in KAT1 (38.5°). (C, G) Comparison of spHCN-WT and the depolarization-activated spHCN-NW mutant. A similar pattern is observed, with a smaller rotational angle in spHCN-NW (41.0°) than in spHCN-WT (53.4°). (D, H) Comparison of open-state hHCN1 (PDB: 8T50) and hERG1 (PDB: 8IO4) shows that this relationship is also conserved in open-state structures, with rotational angles of 22.0° in hERG1-DO and 45.4° in hHCN1-HO. Together, these pairwise comparisons reveal a conserved reduction in VSD–C-linker angular separation in depolarization-activated CNBD channels relative to hyperpolarization-activated counterparts. Although this trend is conserved, the underlying structural displacement shows differences. In animal CNBD channels, the VSD accounts for most of the relative shift, whereas in plant CNBD channels, the C-linker undergoes the larger displacement.

To quantify this domain level rearrangement, we calculated the center-of-mass positions of the VSDs and A′–B′ helices and their angular displacement relative to the central pore axis (Figure 6E–H). Although the extent of displacement varies among family members, the direction is conserved throughout: in animal CNBD channels, the VSD moves more than the C-linker, whereas in plant CNBD channels, the C-linker rotates more (Figure 6B, F). Notably, the same pattern holds in open-state structures of channels with opposing polarity (Figure 6D, H), confirming that the difference in VSD–C-linker placement reflects gating polarity rather than pore state.

### Flip in S4–S5 linker contacts between the A′ and B′ helices determines polarity switch

The intracellular gating interface formed between the S4–S5 linker of one subunit and the A′–B′ helices of the C-linker from the neighboring subunit is a key structural determinant of gating polarity(24, 31). Given our observed pattern of angular displacement of the VSD and C-linker, we examine how these changes alter the interactions at this intracellular gating interface. Specifically, as described with extracellular view in Figure 2G,H, the opposing repositioning of the N- and C-terminal domains is expected to remodel the interface between the S4–S5 linker and the C-linker.

Consistent with this idea, distinct interacting residue pairs are observed at this interface in the WT and mutant channels (Supplementary Movie 4). In spHCN-WT, the S4–S5 linker engages the C-linker through an interaction between N360 in the S4–S5 linker and R510 in the B′ helix (Figure 7A). In contrast, in spHCN-NW, the interaction is mediated by N355 in the S4–S5 linker and D471, S474, and R478 in the A′ helix of the C-linker (Figure 7C). Notably, the positioning of the S4–S5 linker near the B′ helix in spHCN-WT closely resembles that observed in all resting-state HCN channel structures reported to date (Figure 7B). By contrast, the proximity of the S4–S5 linker to the A′ helix in spHCN-NW mirrors the arrangement seen in depolarization-activated channels such as EAG (Figure 7D).

**Figure 7.**
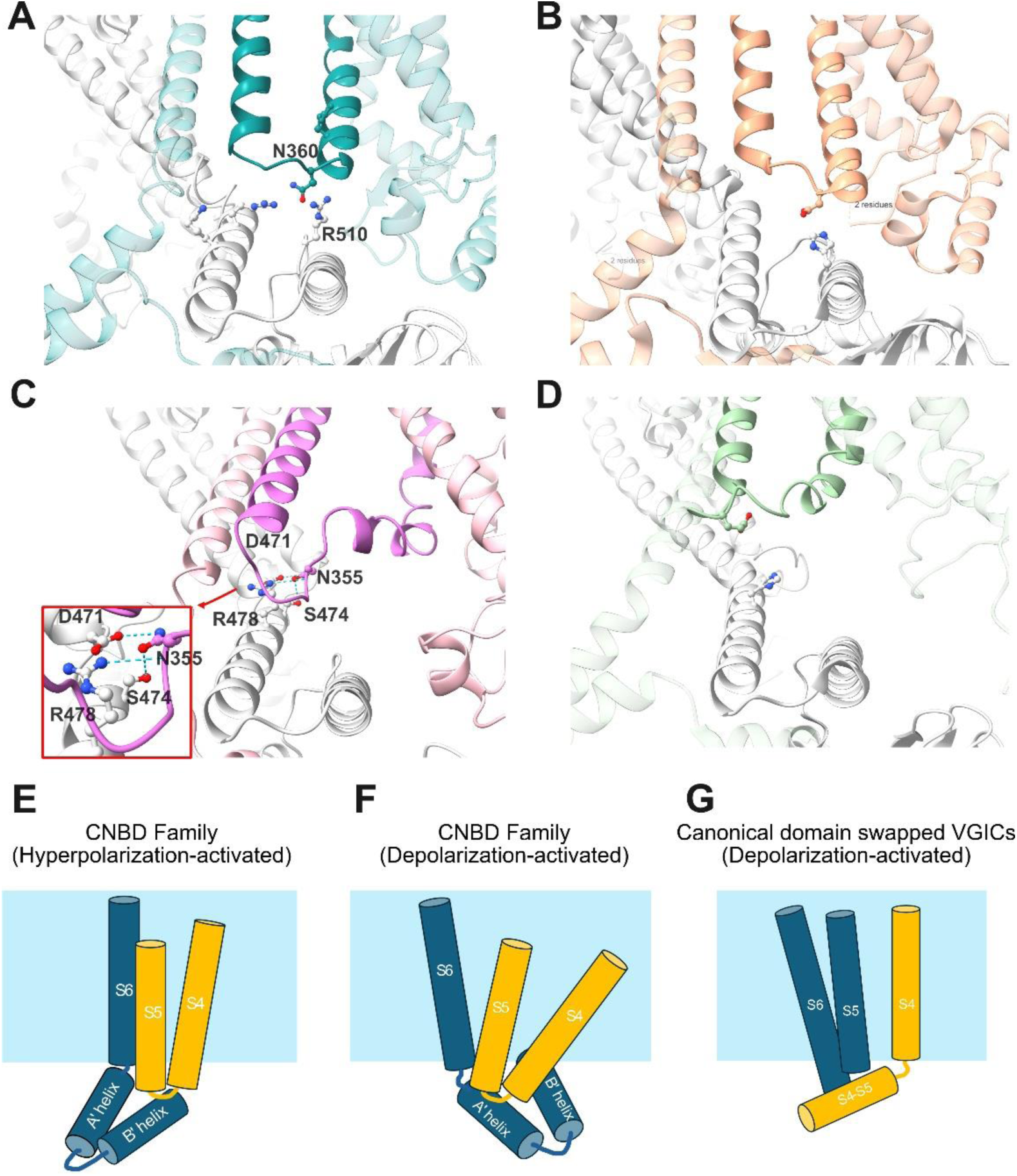
Gating polarity switch is accompanied by a shift in S4–S5 linker contacts from the B′ to the A′ helix of the C-linker. (A) In spHCN-WT, the S4–S5 linker interacts with the C-linker through N360 in the S4–S5 linker and R510 at the end of the B′ helix. (B) A similar interaction between the S4–S5 linker and the B′ helix of the C-linker is observed in wild-type human HCN1 (PDB: 5U6O). (C) In spHCN-NW, the S4–S5 linker interacts with the C-linker A’ helix of a neighboring subunit through N355 in the S4–S5 linker and D471, S474, and R478 in the A′ helix. Inset shows the identified hydrogen bonds between N355 and three residues of another subunit. (D) A similar interaction between the S4–S5 linker and the A′ helix of the C-linker is observed in the depolarization-activated EAG channel (PDB: 8EP1). (E-G) Distinct gating architectures in domain-swapped and non-domain-swapped voltage-gated ion channels. In domain-swapped CNBD channels (E and F), the short S4–S5 linker interacts with the C-linker domain of the neighboring subunit. In hyperpolarization-activated channels, this interaction occurs with the B′ helix of the C-linker, whereas in depolarization-activated channels, it occurs with the A′ helix. Thus, the C-linker helix-turn-helix motif acts as a bidirectional relay that switches gating polarity depending on which of the two helices interacts with S4-S5 linker. (G) In canonical voltage-gated ion channels, the S4–S5 linker interacts with S6 of the neighboring subunit and serves as a unidirectional relay that couples S4 movement to pore opening. The color scheme denotes different subunits.

Remarkably, functional experiments carried out long before the structures of these channels were available provide independent support for the conclusion that switching this interaction underlies the reversal of gating polarity. Prole and Yellen discovered that disulfide cross-bridging between F359, which caps the C-terminal end of S4, and K482, located near the center of the A′ helix of the C-linker, converts spHCN channels into outwardly rectifying ion channels(*22*). Under reducing conditions, however, the same mutant (359C-482C) reverts to inward rectification just like the wild-type channels.

Taken together, these findings support a model in which the C-linker acts as a structural relay that determines whether CNBD channels open in response to hyperpolarization or depolarization. By altering how the intracellular ends of S4 and S5 engage the A′ and B′ helices, channels can rewire the intracellular gating interface and change the polarity of voltage-dependent opening (Figure 7E–G). The same relay principle appears conserved across the CNBD superfamily, suggesting that the A′–B′ helix switch is a general mechanism for encoding voltage-gating polarity.

## Discussion

In this study, we solved the structures of the sea urchin HCN channel and a polarity-flipped mutant to identify the minimal set of features that determine gating polarity. Our structural analyses show that, while the overall architectures of hyperpolarization- and depolarization-activated CNBD channels are remarkably similar, they differ at two levels(*16*, *17*, *28*, *29*). First, the secondary structure of the helices forming the S4-S5 intracellular gating interface is altered. The spHCN-WT structure is very similar to other HCN structures but the S4 segment in spHCN-NW is positioned two helical “click” farther down than in spHCN-WT. In addition, the intracellular end of S4 is partially unwound, a feature remarkably similar to that observed in the open conformation of HCN1(*27*).

Despite S4 adopting an “activated” like conformation, the pore in spHCN-NW remains closed. This likely reflects differences in the structure of S5. In spHCN-NW, the S5 helix is extended such that residues that form the S4-S5 linker in spHCN-WT become part of the S5 helix. This conformation differs markedly from open HCN1, where the intracellular end of S5 is unwound to allow pore opening(*27*). Our functional studies further support the notion that unwinding of the intracellular end of S5 is an important precondition for pore opening in HCN channels.

Second, the channels differ at the quaternary-structure level, where the interface between the S4-S5 linker and the C-linker domain is altered. In CNBD family channels, the S4-S5 linker connecting the VSD and pore interacts with the C-linker of the neighboring subunit. When viewed along the membrane normal, the VSD in spHCN-NW is positioned closer to its corresponding C-linker than in spHCN-WT (Figure 6). Detailed examination of this interface further reveals that the S4-S5 linker is positioned above the A′ helix of the C-linker in depolarization-activated channels, whereas positioning near the B′ helix is associated with hyperpolarization-dependent channels (Figure 7). Thus, this C-linker helix-turn-helix motif serves as a “bidirectional” relay that connects voltage-sensor movement to pore opening. Our structures show that switching interactions at this interface can flip the voltage-gating polarity of CNBD channels.

The ability of these two mutations to invert gating polarity can be understood, at least in part, by their effects on local helix propensity at the intracellular S4-S5 interface. The W355N substitution reduces helical propensity at the base of S4 by replacing a hydrophobic residue with a hydrophilic one(*30*). Notably, W355 aligns near the end of S4 in depolarization-activated EAG and ERG channels (*28*, *31*), so W355N effectively shortens S4 toward the architecture of depolarization-activated family members. Consistent with this, W355N alone increases leak current at depolarized potentials(*23*). Conversely, N370W in S5 replaces a hydrophilic residue with a hydrophobic one, thereby increasing helical propensity and likely promoting extension of the S5 helix at its intracellular end. The corresponding position in EAG and ERG channels is also hydrophobic(*19*). Interestingly, these local secondary-structure changes are also predicted by AlphaFold 3 (Figure S2). However, the experimentally observed changes at the quaternary-structure level are not reflected in the AlphaFold models. Our structures of mutant and wild-type spHCN show that two mutations also reposition interacting residues to stabilize distinct interfacial arrangements.

Hyperpolarization-dependent gating is unusual because most voltage-gated ion channels are depolarization-activated. Yet within the CNBD family, hyperpolarization dependence appears to have arisen independently at least twice during evolution(*32*, *33*): once early in the metazoan branch that includes EAG and HCN channels, and again in the plant CNBD family that includes KAT1 (*34*) and SKOR channels. These observations suggest that the shared scaffold of six transmembrane helices coupled to a cytosolic C-linker and CNBD provides a versatile framework for the evolution of distinct voltage-gating phenotypes. But more importantly, our structural analysis shows that remodeling of the VSD-C-linker interface strongly tracks with gating polarity, not only in the spHCN and its depolarization-activated counterpart, but also across the tree of life in both plant and mammalian channels.

Electromechanical coupling in this channel family is likely mediated by both the pore-VSD interface (an intra-subunit pathway) and the VSD-C-linker interface (an inter-subunit pathway). Mutations in the S4-S5 interface alter electromechanical coupling in these channels(*19*, *20*). Similarly, mutations in the C-linker domain also alter the ability of HCN channels to gate(*20*). Our structures also suggest that these two pathways for electromechanical coupling are not completely independent. Although the two mutations in spHCN-NW lie at the intracellular S4-S5 interface, they also remodel the VSD-C-linker interface to resemble that of depolarization-activated channels, showing that local changes at the S4-S5 interface can propagate a broader quaternary rearrangement that rewires electromechanical coupling.

In sum, our findings indicate that gating polarity in CNBD channels is not encoded by any single structural element. Rather, it emerges from coupling between local secondary-structure changes at the S4-S5 interface and the broader quaternary arrangement of the VSD and C-linker. This structural framework helps explain how a small number of substitutions can redirect electromechanical coupling and invert the polarity of voltage-dependent gating.

## Acknowledgements

We thank Audrey Chinn, Ziao Fu, and Wayland Cheng for helpful comments and discussions, and members of the Chanda laboratory for their input throughout the project. We also thank John Cowgill for assistance with initial screening and construct optimization for mammalian cell expression of spHCN. Cryo-EM data collection for spHCN-WT and was performed at the Washington University Center for Cellular Imaging (WUCCI) with help from Brock Summers, Katherine Basore and Bradley Readnour. This facility is supported by Washington University School of Medicine, the Children’s Discovery Institute of Washington University and St. Louis Children’s Hospital, and the Foundation for Barnes-Jewish Hospital. Cryo-EM data collection for spHCN-NW with DM was performed at the University of Missouri with help from Dr. Ziao Fu. This work was supported by grants from the National Institutes of Health to B.C. (R35NS116850), P.Y. (R01GM143440), and by a McDonnell Neuroscience award to B.C.

## Materials and Methods

### Constructs

The cDNA encoding spHCN (NM_214564.1) with an internal deletion of 81 codons close to the C-terminus (679-759, and referred as spHCN-WT) was cloned into multiple vectors seamlessly using FastCloning method(*35*). Specifically, for patch-clamp study, the spHCN-Δ81C-TGP was cloned into the pEG vector(*36*). For *Xenopus laevis* oocyte expression, spHCN-Δ81C-TGP was cloned into pUNIV vector(*37*). For cryo-EM structural study, the BRIL-spHCN-Δ81C-TGP was cloned into pPICZ-B vector (https://www.thermofisher.com/order/catalog/product/V19020). The cDNA of spHCN-Δ81C was followed by the DNA sequences encoding an HRV-3C protease cutting site and a thermal stable green fluorescent protein: thermal green protein (TGP)(*25*), and a 10His-tag. The N-terminal amorphous region (1-164 residues) was replaced by the BRIL (apocytochrome b562 with mutations M7W, H102I, R106L)-coding sequence for both the wild type and double mutant constructs. This replacement does not result in significant change in structure compared to that without BRIL replacement (data not shown), but with improved resolution in the voltage sensor. All constructs were sequenced across entire coding region by Sanger method.

Site-directed mutagenesis: The double mutant of spHCN-Δ81C-W355N-N370W-TGP in pPICZ_B (with N-terminally-replaced flag-BRIL), pEG, and pUNIV vectors and other mutations of spHCN-Δ81C in pUNIV vector were made with QuikChange mutagenesis method(*38*) using Q5 DNA polymerase (New England Biolab, Ipswich, MA). The mutations were confirmed by sequencing the entire coding region of each clone by Sanger method(*39*).

### Patch-clamp

spHCN-Δ81C-TGP-pEG wild type and double mutant were transfected into HEK293 cells with cellfectin (ThermoFisher Scientific, Waltham, MA). Two days after transfection, the cells with green fluorescence were used for the whole cell patch-clamp recording. Recording electrodes (Drummond scientific, OD 1.6mm) with a resistance of around 2-4 MΩ were pulled using P-97 puller (Sutter Instrument Co.) and filled with intracellular pipette solution : 130mM KCl, 10mM NaCl, 1mM EGTA, 5mM HEPES, 0.5mM MgCl2, 2mM ATP disodium salt, 500 µM cAMP, pH 7.35, Osmolarity: 295 mOSm. The extracellular solution was 130mM NaCl, 3mM KCl, 1.8mM CaCl2, 5mM HEPES, 0.5mM MgCl2, pH 7.4, Osmolarity: 310 mOsm. Whole-cell recordings were obtained at room temperature (23°C) using an Axopatch 200A amplifier, a Digidata 1550B digitizer and pCLAMP software (version 10.7, Molecular Devices). Recordings were low pass filtered at 5 kHz and sampled at 20 kHz.

### Two-electrode voltage clamp

Capped cRNA was synthesized by *in vitro* transcription using linearized DNA and the mMESSAGE mMACHINE T7 Transcription Kit (ThermoFisher Scienitific). cRNA was then injected into the cytoplasm of *Xenopus laevis* oocytes using a Drummond Nanoject II microinjector (Drummond Scientific, Broomall, PA). The amount of the injected cRNA was 29 - 86 ng with volume of 23 - 46 nL. Oocytes were then incubated in the oocyte storage solution with ND96 w/Ca2+ (96 mM NaCl, 2 mM KCl, 1 mM CaCl_2_, 1 mM MgCl2, 5 mM HEPES), 50 mg/L Gentamycin Sulfate, 50 mg/L Ciprofloxacin, 100 mg/L Tetracycline HCl, 1x (100 units/L P, 100 µg/L S) Penicillin-Streptomycin, 500 mg/L BSA, 100 mg/L Amikacin hydrate, 275 mg/L Sodium Pyruvate, pH to 7.4 with 1M NaOH for 24 - 48 hours at 17°C before recording.

*Xenopus laevis* ovary (Xenopus1, Dexter, MI) were treated with Collagenase A from *Clostridium histolyticum* (lyophilized from Sigma-Aldrich, St. Louis, MO) to isolate oocytes. A two-electrode voltage-clamp was used for electrophysiological recordings with amplifier of Dagan CA-1B. The output current was low pass filtered at 5 kHz and digitized at 10 kHz with Axon Instruments Digidata 1440A (Molecular Devices, San Jose, CA) and Clampex 10.7 (Molecular Devices). The recording electrodes were pulled with a Sutter P-97 puller (Sutter Instrument, Novato, CA) and filled with 3 M KCl with a resistance of 0.5-0.8 MΩ using 4-inch thin-wall glass with filament (1.5 O.D. / 1.12 I.D.) (World Precision Instruments, Sarasota, FL). Recording chamber was connected to signal ground through an agarose bridge with 3% agarose in 3 M KCl.

The extracellular solution for oocyte recording is the same as reported for spHCN and its same double mutant:^20^ 96 mM NaCl, 2 mM KCl, 1.8 mM MgCl2, and 5 mM HEPES pH 7.4, supplemented with 100 µM LaCl_3_ to block endogenous channels of the oocyte. After each recording, the recording solution was exchanged to the same solution plus 1mM ZD7288 (Tocris, Bio-Techne Corporation, Minneapolis, MN) to block HCN currents, and the recording was repeated as the control for background leak current used for current subtraction for each oocyte. Voltage step protocols were designed with the tail potentials where the leak current is close to zero.

### Analysis of Electrophysiological Recordings

Peak tail currents were normalized to the maximum current amplitude for each oocyte. I/Imax values are then averaged with error bars representing the standard error of the mean (SEM) using Origin Pro (version 2022b). For visualization, the normalized tail currents vs voltage plots of the two-electrode voltage-clamp recordings in Figure 3D were fit using least squares fitting to a sum of two Boltzmann equation with the following form:

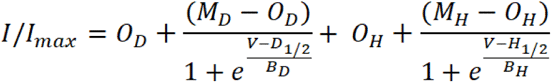

where V: Voltage, O_D_: Offset current of depolarization activation curve, M_D_: Maximum current of depolarization activation curve, D_1/2_: half maximal activation voltage of depolarization activation curve, B_D_: slope factor of depolarization activation curve, O_H_: Offset current of hyperpolarization activation curve, M_H_: Maximum current of hyperpolarization activation curve, H_1/2_: half maximal activation voltage of hyperpolarization activation curve, and B_H_: slope factor of hyperpolarization activation curve.

For visualization of the patch-clamp recordings in Figure S1A,B, normalized tail currents vs voltage plots were fit to a single Boltzmann equation with the following form:

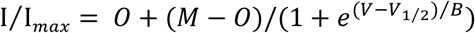

where V: Voltage, O: Offset current, M: Maximum current, V_1/2_: half maximal activation voltage, B: slope factor.

### Protein expression and purification

For protein expression, the linearized cDNA (with PmeI) in pPICZ-B vector was transformed into *Pichia Pastoris* (SMD1163H strain) with electroporation using 1mm cuvette and 1.2kv voltage, 25µF capacitance, and 200 Ω resistance with Bio-Rad Gene Pulser II (Bio-Rad, Hercules, CA, USA). The cells were then plated onto YPDS (Yeast Extract, N-Z case plus, Dextrose, Sorbitol) agar plates containing 800 mg/ml zeocin. After 3-4 days of selection, 5 colonies of the recombinant yeast cells were picked for each construct for small-scale expression screening for positive clones using fluorescent size-exclusion chromatography (FSEC). A clone with the highest putative tetrameric peak fluorescence was selected for large-scale expression. Briefly, each liter of culture in BMG (buffered minimal glycerol medium) was inoculated with a 40ml overnight starter culture of the recombinant yeast in YPD medium (Yeast extract, N-Z case plus, dextrose) at 30°C. After 24 hours of culture at 30°C with shaking, the protein induction was initiated by replacing BMG medium (centrifuged at 3000 × g for 10 min at 20°C) with 1 liter of BMM (buffered minimal methanol) medium with 0.7% methanol, and shaken at 25°C. After 24 hours of culture, 4 ml methanol was added, and the culture was continued for 24 hours at 25 °C with shaking. The cells were then harvested by centrifugation at 5000xg for 15 min at 4°C, and the pellets were flash frozen in liquid nitrogen and then stored at -80°C for later use.

For membrane preparation, the frozen cell pellets were milled into powder with a Mixer Mill (Retsch, MM400) in a 50ml mill jar, 5g of pellets each time. The milled pellets were then resuspended in TKGE buffer (50mM Tris, 300mM KCl, 10%Glycerol, 1mM EDTA, with 1x protease inhibitor cocktail (Sigma), pH 8.0) and homogenized to full suspension. The membrane in the homogenized suspension was pelleted with ultracentrifugation at 100,000 x g at 4°C for 40 min. The membrane pellets were then rinsed with TK buffer (40mM Tris, 200mM KCl, pH 8.0) and resuspended in 2 x solubilization buffer (40 mM Tris, 300 mM KCl, 4 mM DTT, 2 x protease inhibitor, 10% glycerol, pH8.0) without detergent and homogenized with a Dounce homogenizer. The homogenized membrane prep was then aliquoted to 2ml tubes, flash frozen in liquid nitrogen, and stored at -80°C.

For protein purification, the membrane prep aliquots were thawed and mixed with equal volume of 2 x detergent solution (1% Lauryl Maltose Neopentyl Glycol (LMNG) and 0.12% Cholesteryl Hemisuccinate (CHS)), and the membrane proteins were solubilized at 4°C with rotation for 2 hours. After 40,000 x g centrifugation for 40 min at 4°C, the supernatant with solubilized membrane proteins was passed through a gravity-driven Ni-NTA agarose (QIAgen, Germantown, MD) column with 1ml bed volume 3 times, washed with 50ml wash buffer30 (20 mM Tris, 200 mM KCl, 2 mM DTT, 0.02% GDN, 30mM imidazole, pH 8.0), then with 20ml of wash buffer80 (similar to wash buffer 1, but with 80mM imidazole) and eluted with 5 x 1ml elution buffer (similar to wash buffer 1, but with 250mM imidazole). The eluted protein was placed in icy water (0°C) in cold room overnight, then concentrated with 100kd cutoff spin concentrator (Amicon Centrifugal Filter Units, MiliporeSigma, St., Louis, MO) to 350 µl. After centrifugation at 21,000 x g for 20 min to get rid of protein aggregates, the supernatant was injected into the Superose 6 increase 10/300 size exclusion column (Cytiva, Wilmington DE) for further purification in SEC buffer (20 mM Tris, 200 mM KCl, 2 mM DTT, 0.02% GDN, pH 8.0) using an AKTA Pure system (Cytiva, Marlborough, MA). The column outflow was collected using a fraction collector. The fractions corresponding to the tetrameric peak were collected and further concentrated for final sample preparation for cryo grid freezing using Quantifoil 1.2/1.3 300M copper or gold grids (Ted Pella Inc., Redding, CA). n-Decyl-β-D-Maltopyranoside (DM, Anatrace Maumee, OH) was added to spHCN-NW sample to the final concentration of 1.8mM immediately before grid freezing.

### Cryo-EM

Fractions of the peak corresponding to the tetramer were concentrated using a 100kDa spin concentrator to prepare final protein solutions with multiple concentrations ranging from 4.5-6.5mg/ml. Since cutting off TGP resulted in the tetrameric structure breaking down into a dimer (Figure S1F), both the wild-type and double-mutant spHCN-TGP were imaged with TGP and with BRIL. Imaging for spHCN-WT was performed in a Glacios 200kV Cryo-TEM system (ThermoFisher Scientific, Waltham, MA) fitted with a Falcon 4 direct electron detector. Imaging for spHCN-NW was performed in a ThermoScientific Titan Krios G4 Cryo-TEM system. The imaging parameters are listed in Table S1.

### Single particle analysis

Single particle analysis was performed with cryoSPARC 4.4.1 (**Cryo**-EM **S**ingle **P**article **A**b-Initio **R**econstruction and **C**lassification)^21^ for spHCN-WT and cryoSPARC 5.0.2 for spHCN-NW in an Exxact workstation with 4 NVIDIA GeForce RTX 3090 GPUs. The flowcharts of the single particle analysis are shown in Figure S3 for spHCN-WT and Figure S5 for spHCN-NW. Briefly, the cryo-EM micrographs were imported from an external hard drive. After patch motion correction and patch CTF estimation, the exposures were manually curated to exclude the micrographs with crystalline ice, and those with CTF fits worse than 6 Å. Particles with size ranging 160-200Å then were picked with a blob picker and extracted with a box size of 256 pixels. The extracted particles were then 2D classified, and the 2D classes with channel-like structures were selected. The corresponding particles from the selected 2D classes were used for *ab-initio* 3D construction for the first 3D map, which was then refined with non-uniform refinement. The 3D map was then utilized to create 2D projections for template-based particle picking with a particle diameter of 180Å and a minimum separation distance of 0.65 particle widths. After inspection of the picked particles and manually curating them to achieve a reasonable particle density without overlapping, the particles were extracted and subjected to two rounds of 2D classification. The particles from the final selection of good 2D classes were used for *ab-initio* 3D construction and non-uniform refinement. The map was then low-pass filtered to 15Å before heterogeneous refinement. The intact, high-resolution classes from heterogeneous refinement then underwent non-uniform refinement. For the spHCN-NW mutant, the final map with the highest resolution was selected for symmetry expansion and subjected to 3D-classification to separate out particles with higher resolution for local refinement. The final global-and-locally-refined maps were further processed with deepEMhancer^22^ with the deepEMhancer(*40*) with highRes option to guide model building for spHCN-WT or B-factor sharpened maps for composite map generation for model building for spHCN-NW.

### Model building

The AlphaFold model of spHCN monomer (AF-O76977) was downloaded from AlphaFold Protein Structure Database (https://alphafold.ebi.ac.uk/search/text/akt1) (*41*), or tetramer generated from AlphaFold 3 (<u>AlphaFold Server (google.com)</u>)(*42*) for spHCN-WT. The tetramer model for spHCN-NW was generated by AlphaFold3 and CryoAtom2 (https://github.com/YangLab-SDU/CryoAtom). Low confidence region of AlphaFold3 model was replaced by CryoAtom2 model. The model of spHCN was fitted to the cryo-EM density using UCSF ChimeraX 1.8(*43*, *44*). The model was then manually adjusted to fit the electron density map in WINcoot (*45*), and then further refined in PHENIX (Python-based Hierarchical ENvironment for Integrated Xtallography) (*46*).

## Author contributions

YC: Designed experiments and performed molecular cloning, mutagenesis, protein expression and purification, and single particle analysis, model building, interpreted data, and prepared figures and manuscript.

JM: performed negative staining and single particle analysis, model building.

JLL: performed two-electrode voltage-clamp recording

JC: performed initial protein expression and purification experiments in HEK293 cells

VI: performed patch-clamp recording

PY: guided cryo-EM experiments and analysis

BC: Conceived and designed experiments, interpreted data, prepared and revised the manuscript, obtained funding and supervised this pre

