## Supplementary Figures and Tables for "Convergent restructuring of the VSD-C-linker interface underlies gating polarity across CNBD channels"

**Table S1. Cryo EM data collection, refinement and validation statistics**

| | BRIL-spHCN-Δ81C-TGP<br>EMD-77399<br>PDB 36DD | Flag-BRIL-spHCN-Δ81C-TGP-W355N-N370W<br>EMD-90560, EMD-90537, EMD-90546, PDB 40WM |
| --- | --- | --- |
| **Data collection and processing** | | |
| Magnification | 120,000x | 130,000x |
| Voltage (kV) | 200 kV | 300 kV |
| Electron exposure ($e–/Å^2$) | 42.34 $e/Å^2$ | 42.00 $e/Å^2$ |
| Defocus range (μm) | -0.8 to -2.2 µm | -0.8 to -1.6 µm |
| Pixel size (Å) | 1.184 Å | 0.93 Å |
| Symmetry imposed | C4 | C4 |
| Initial particle images (no.) | 613,049 | 313,753 |
| Final particle images (no.) | 138,964 | 74,797 |
| Map resolution (Å) | 3.07 Å | 3.18 Å |
| FSC threshold | 0.143 | 0.143 |
| Map resolution range (Å) | 3-5 $Å^2$ | 2-6 $Å^2$ |
| **Refinement** | | |
| Initial model used (PDB code) | AF3 model | AF3 + CryoAtom models |
| Model resolution (Å) | 3.4 Å | 3.1 Å |
| FSC threshold | 0.143 | 0.143 |
| Model resolution range (Å) | 2.8-3.2 Å | 2.6-3.6 Å |
| Map sharpening *B* factor ($Å^2$) | -80 | -30 |
| Model composition | | |
| Non-hydrogen atoms | 15,424 | 15,080 |
| Protein residues | 1932 | 1944 |
| Ligands | 0 | 0 |
| *B* factors ($Å^2$) | | |
| Protein | 77.63 | 122.13 |
| Ligand | N/A | N/A |
| R.m.s. deviations | | |
| Bond lengths (Å) | 0.004 | 0.007 |
| Bond angles (°) | 0.892 | 0.645 |
| Validation | | |
| MolProbity score | 1.57 | 1.42 |
| Clashscore | 6.34 | 3.76 |
| Poor rotamers (%) | 0.12 | 0.53 |
| Ramachandran plot | | |
| Favored (%) | 96.61 | 96.27 |
| Allowed (%) | 3.39 | 3.73 |
| Disallowed (%) | 0 | 0 |

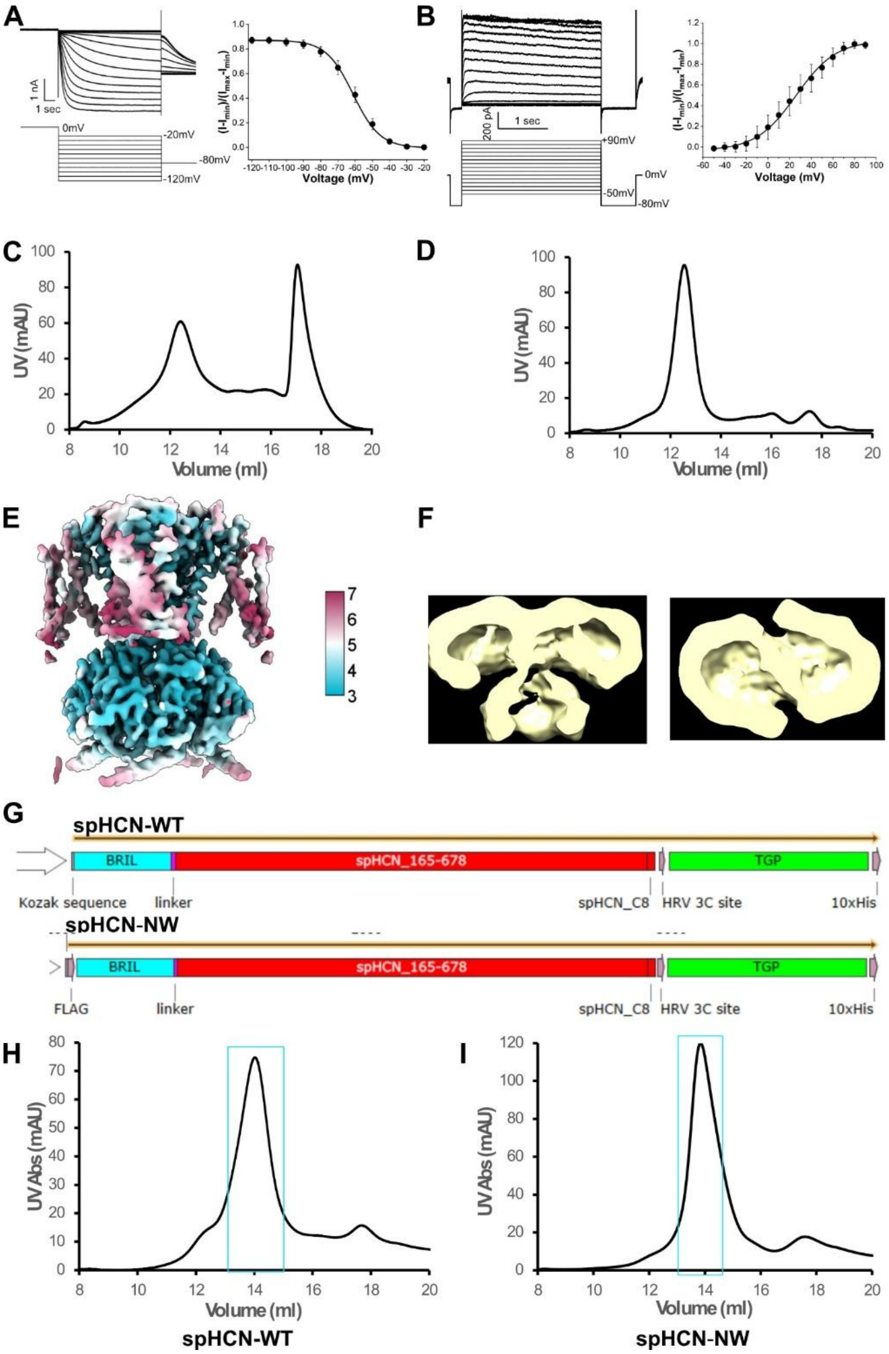


**Figure S1. Functional test of spHCN WT and double mutant after 81 residue deletion in C-terminal domain SEC profiles and/or maps of the initial constructs and final constructs.** (A) Raw current traces (left) induced by voltage pulses in the HEK293 cells transfected with spHCN-WT (with Δ81C) channel. I-V plot (right) of the average tail current vs membrane potential (right, N=5). The line is the nonlinear fit of the average data to a single Boltzmann equation. (B) Raw current traces (left) induced by voltage pulses in the HEK293 cells transfected with the spHCN-MUT (with d81C) channel. I-V plot (right) of the average steady-state current vs membrane potential (right, N=4) with a $V_{1/2}$ of 27.8±9.7mV. The line is the non-linear fit of the average data to a single Boltzmann equation. (C, D) SEC profiles of spHCN-Δ81C EGFP (C) and spHCN-Δ81C-TGP (D) expressed in *Pichia pastoris.* (E) Cryo-EM map of spHCN-Δ81C-TGP. Note that the VSDs are of relatively low resolution. (F) 3D map of the dimer for spHCN-Δ81C-TGP after cleaving off the TGP. (G) Final constructs of spHCN-WT (BRIL-ΔN-spHCN-Δ81C-TGP) and spHCN-NW (Flag-BRIL-ΔN-spHCN-Δ81C-W355N-N370W-TGP) in pPICZ-B. (H, I) The SEC profiles of spHCN-WT (H), and spHCN-NW (I). The rectangular boxes indicate the fractions collected for subsequent cryo-EM imaging.

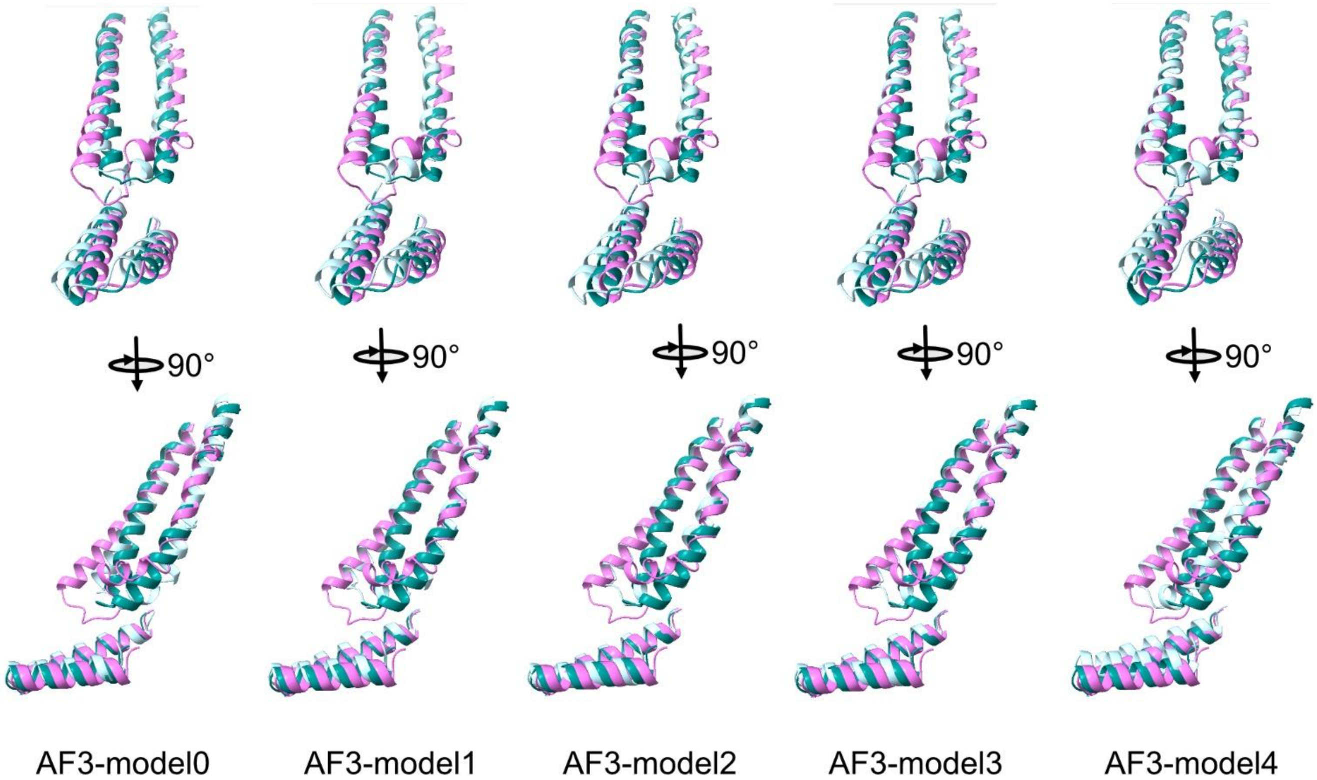


**Figure S2. Comparison of AlphaFold models with the cryo-EM structures.** AlphaFold3 models (light blue) of spHCN-NW in comparison with experimentally derived models of spHCN-WT (teal) and the spHCN-NW model (orchid) in S4-S5 and C-linker A’-B’. Note that while the S4 helix breaking point is predicted by all five models, complete S5 tilting is only seen in four models (models 1-4), but not in model_0. Model_4 is the only model whose S4 registry in the down position matches the experimental result. The loop region across all AF3 models is less accurate than the experimental data.

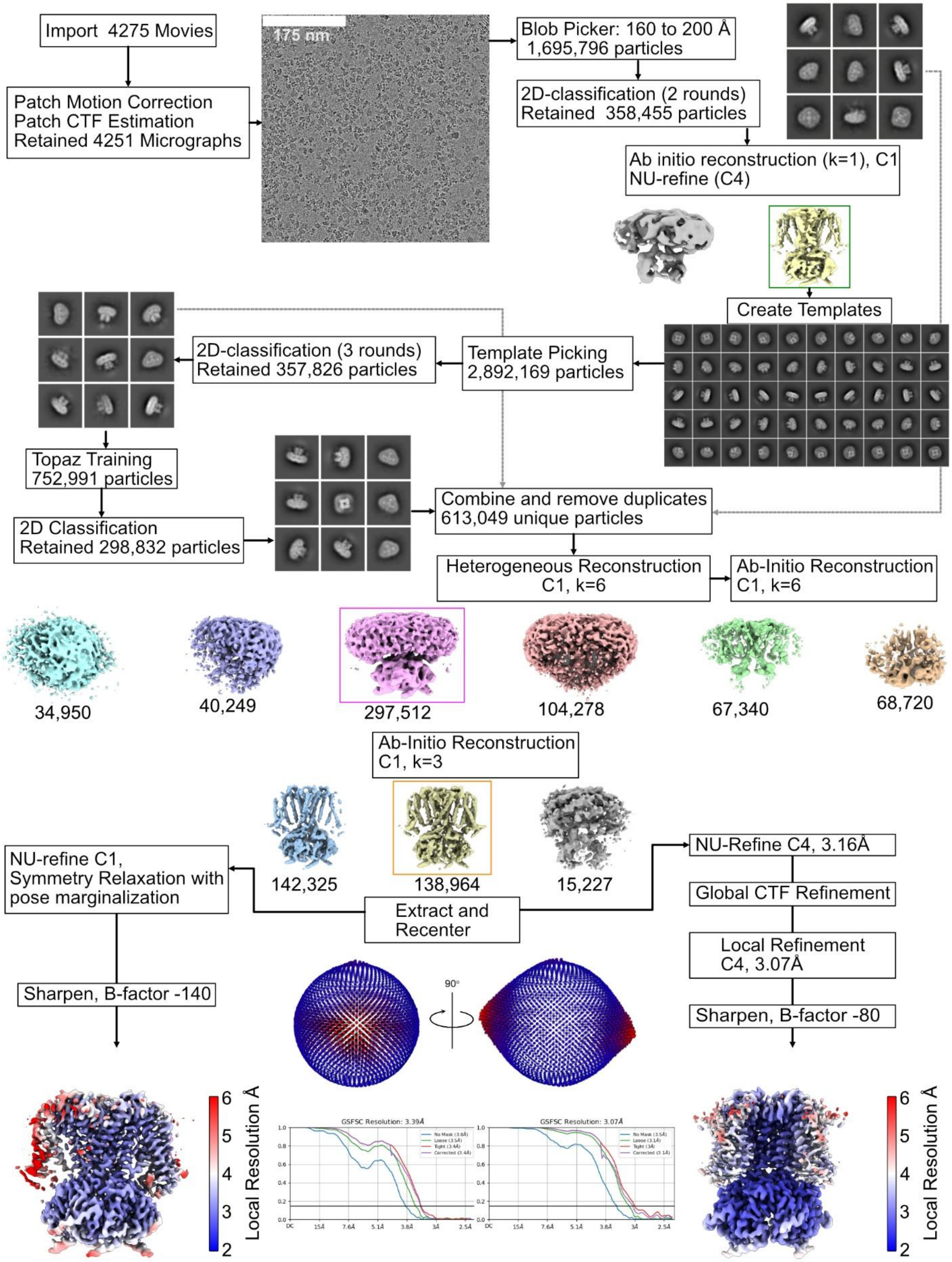


**Figure S3. Flowchart for spHCN-WT single particle analysis**

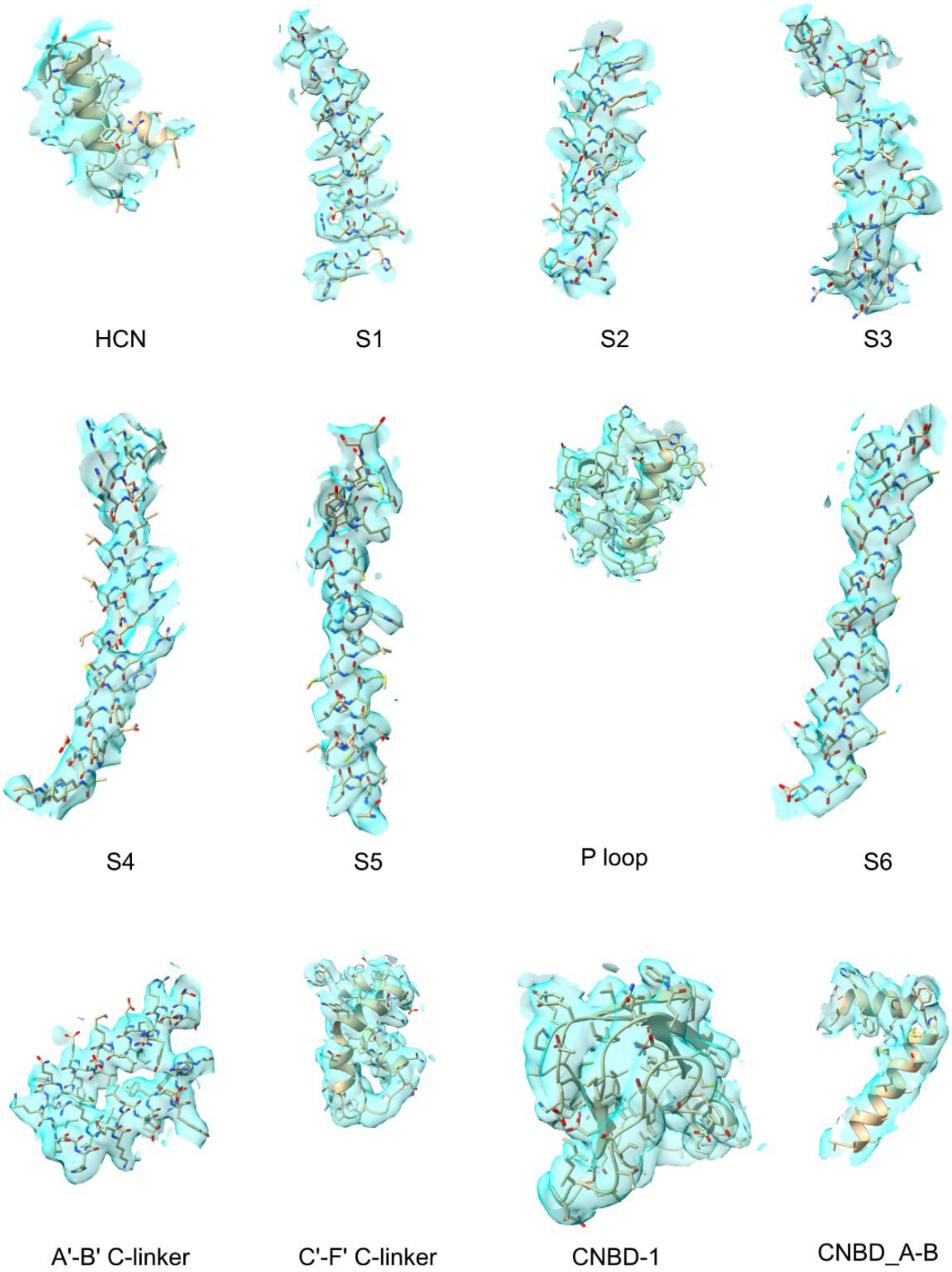


**Figure S4. Segmented display of spHCN-WT model and map**

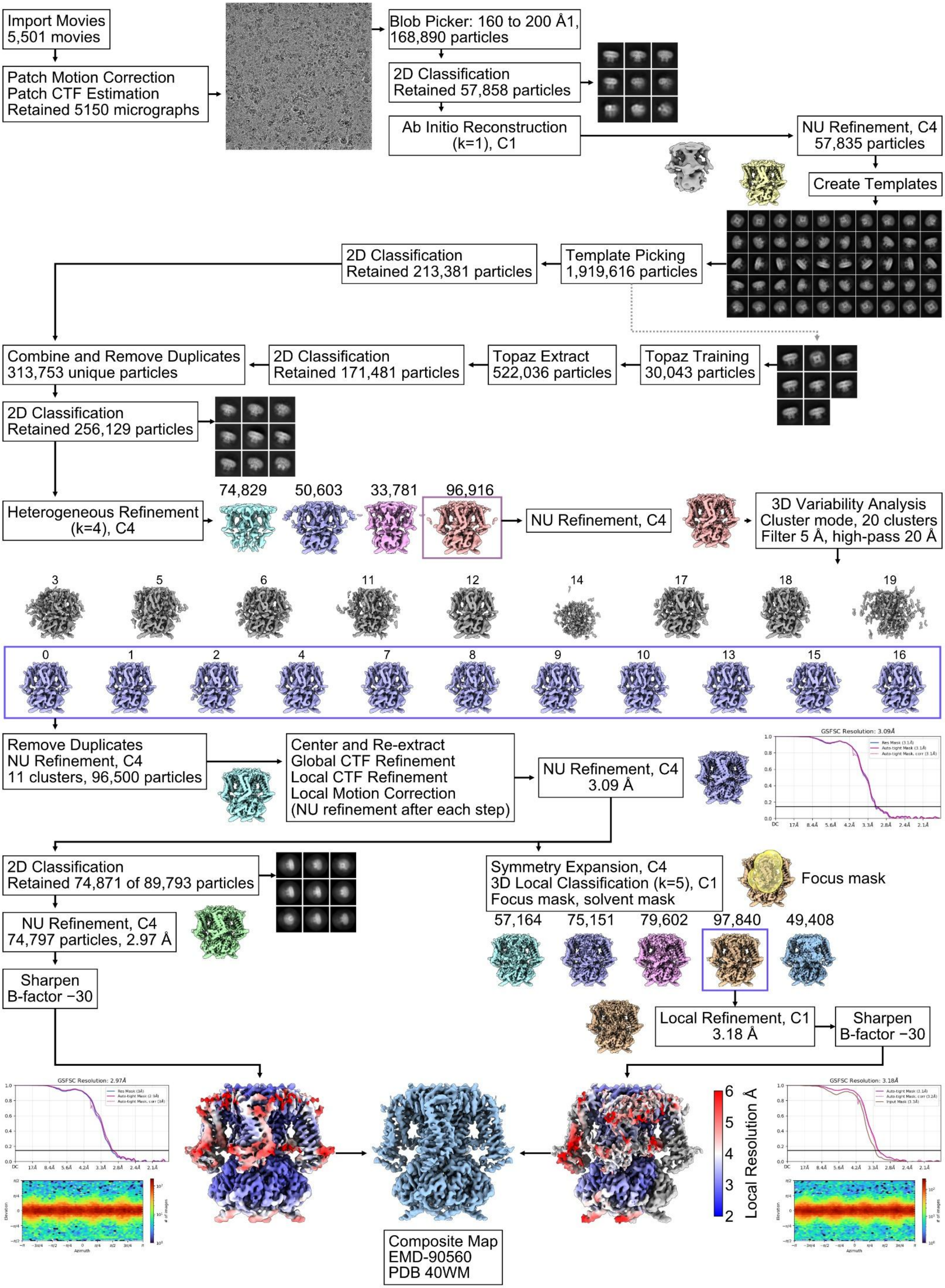

Import Movies
5,501 movies

Patch Motion Correction
Patch CTF Estimation
Retained 5150 micrographs

Blob Picker: 160 to 200 Å1,
168,890 particles

2D Classification
Retained 57,858 particles

Ab Initio Reconstruction
(k=1), C1

NU Refinement, C4
57,835 particles

Create Templates

Template Picking
1,919,616 particles

2D Classification
Retained 213,381 particles

Topaz Training
30,043 particles

Topaz Extract
522,036 particles

2D Classification
Retained 171,481 particles

Combine and Remove Duplicates
313,753 unique particles

2D Classification
Retained 256,129 particles

Heterogeneous Refinement
(k=4), C4

74,829
50,603
33,781
96,916

NU Refinement, C4

3D Variability Analysis
Cluster mode, 20 clusters
Filter 5 Å, high-pass 20 Å

3 5 6 11 12 14 17 18 19

0 1 2 4 7 8 9 10 13 15 16

Remove Duplicates
NU Refinement, C4
11 clusters, 96,500 particles

Center and Re-extract
Global CTF Refinement
Local CTF Refinement
Local Motion Correction
(NU refinement after each step)

NU Refinement, C4
3.09 Å

GSFSC Resolution: 3.09Å
Res Mask (3.1Å)
Auto-tight Mask (3.1Å)
Auto-tight Mask, corr (3.1Å)
1.0 0.8 0.6 0.4 0.2 0.0
DC 17Å 8.4Å 5.6Å 4.2Å 3.3Å 2.8Å 2.4Å 2.1Å

2D Classification
Retained 74,871 of 89,793 particles

NU Refinement, C4
74,797 particles, 2.97 Å

Sharpen
B-factor −30

Symmetry Expansion, C4
3D Local Classification (k=5), C1
Focus mask, solvent mask

Focus mask

57,164
75,151
79,602
97,840
49,408

Local Refinement, C1
3.18 Å

Sharpen
B-factor −30

GSFSC Resolution: 2.97Å
Res Mask (3Å)
Auto-tight Mask (2.9Å)
Auto-tight Mask, corr (3Å)
1.0 0.8 0.6 0.4 0.2 0.0
DC 17Å 8.4Å 5.6Å 4.2Å 3.3Å 2.8Å 2.4Å 2.1Å

Elevation
π/2 π/4 0 −π/4 −π/2
−π −3π/4 −π/2 −π/4 0 π/4 π/2 3π/4 π
Azimuth
$10^2$ $10^1$ $10^0$
# of images

Local Resolution Å
6 5 4 3 2

GSFSC Resolution: 3.18Å
Auto-tight Mask (3.1Å)
Auto-tight Mask, corr (3.2Å)
Input Mask (3.3Å)
1.0 0.8 0.6 0.4 0.2 0.0
DC 17Å 8.4Å 5.6Å 4.2Å 3.3Å 2.8Å 2.4Å 2.1Å

Elevation
π/2 π/4 0 −π/4 −π/2
−π −3π/4 −π/2 −π/4 0 π/4 π/2 3π/4 π
Azimuth
$10^2$ $10^1$ $10^0$
# of images

Composite Map
EMD-90560
PDB 40WM

### Figure S5. Flowchart for spHCN-NW data analysis

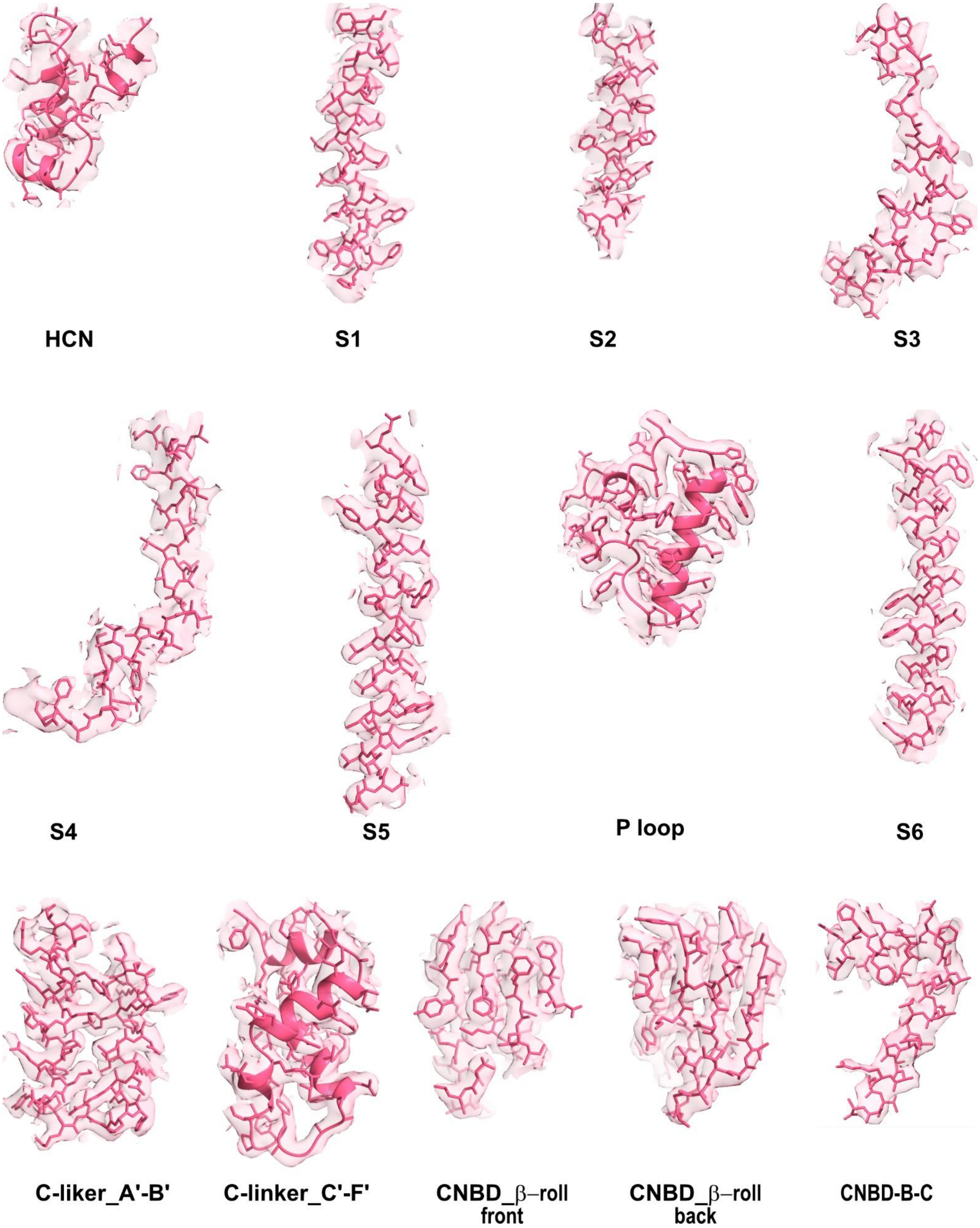

**Figure S6. Segmented display of spHCN-NW model and map**
